# Prebiotic composition shapes taxonomic and functional remodeling of older-adult gut microbiomes

**DOI:** 10.64898/2026.12.03.771285

**Authors:** Ailing Zhang, Qing Wu, Hongye Qin, Janice Mayne, Zhibin Ning, Nadine Mauri, Andrew Frank, Daniel Figeys

## Abstract

Fermentable substrates can reshape older-adult gut microbiomes, but taxonomic, functional and metabolic responses may diverge. We combined ex vivo fermentation, data-independent acquisition metaproteomics and targeted metabolite profiling to assess responses of microbiomes from 16 older adults (10 with mild cognitive impairment, 6 without) to three prebiotic ingredients, tested individually and in four formulations. Treatment composition generated distinct taxonomic, functional and metabolic responses. Microbiome-level functional redundancy increased under all treatments, while taxon-resolved analyses revealed treatment-dependent changes in the microbial contributors supporting expressed functions. Overall responsiveness and PBS-cultured community profiles did not differ significantly by cognitive status, but selected formulations showed exploratory MCI-associated differences in response organization. Together, these findings highlight the distinct but complementary information provided by functional abundance, contributor organization and metabolite responses.

## Introduction

The gut microbiome is an important and potentially modifiable component of health in later life^1^. Age-associated differences in diet, medication use, gastrointestinal physiology and immune function contribute to substantial variation in microbial community composition and activity among older adults^2^. Altered gut microbial profiles have also been reported in individuals with mild cognitive impairment (MCI) and Alzheimer’s disease^3^, while dietary intervention studies indicate that the older-adult microbiome remains responsive to nutritional modification^4^. However, most studies have focused on baseline microbiome differences or responses to complex dietary patterns, and whether cognitive status is associated with variation in microbiome responses to selected dietary substrates remains unclear.

Fermentable dietary carbohydrates offer a controlled means of modifying microbial activity and the production of metabolites such as short-chain fatty acids (SCFAs)^5,6^. Their effects depend on carbohydrate type and structure, as well as the functional capacity of the recipient microbiome^7^. Oligosaccharides, non-starch polysaccharides and resistant-starch-rich food ingredients differ in chemical composition, accessibility and the microbial systems required for their utilization, and may therefore engage different degraders and fermentation pathways. Human studies have shown that different types of dietary fiber can produce distinct microbiome and metabolite responses^8,9^. However, comparatively little is known about how different fermentable carbohydrate ingredients, either alone or in combinations, influence older adult microbiomes under standardized conditions.

A major limitation of microbiome intervention studies is that taxonomic composition and functional potential do not necessarily indicate which microbial activities are expressed during carbohydrate fermentation. Metaproteomics directly measures microbial proteins and can connect expressed functions with their taxonomic contributors, providing information that is not available from taxonomic profiling alone^10,11^. When combined with ex vivo fermentation, this approach allows the same defined ingredient panel to be tested across individual donor microbiomes while retaining donor-specific compositional and functional characteristics^12^. Integration with targeted metabolite analyses can further relate protein-level responses to fermentation products. This combined framework is therefore suitable for evaluating both the magnitude and organization of microbiome responses to nutritional perturbations.

Here, we used a controlled RapidAIM^13^ ex vivo fermentation workflow to examine the responses of fecal microbiomes from older adults with and without MCI to three candidate prebiotic ingredients and four defined formulations. The substrates comprised raffinose, an α-galactoside oligosaccharide; arabinoxylan, a complex non-starch polysaccharide; and green banana flour, a resistant-starch-rich whole-food ingredient. We integrated data-independent acquisition metaproteomics with targeted measurements of metabolites. We aimed to determine how ingredient identity and formulation influence taxonomic, functional and metabolic responses, whether expressed functions are supported by different microbial contributors across treatments, and whether MCI status is associated with differences in microbiome responsiveness to selected substrates.

## Results

### Raffinose-associated diversity loss reflects a more uneven taxonomic structure

Briefly, the responses of 16 donor microbiomes to seven individual or combined prebiotics, and matched PBS controls were assessed in triplicate using the RapidAIM assays (Fig. 1a), yielding 384 culture samples. 788 genomes were identified across all samples. Microbial communities were highly donor-specific, with each donor maintaining a broadly similar taxonomic profile across treatments, although treatment-associated changes varied among donors (Supplementary Fig. 1a).

**Figure 1.**
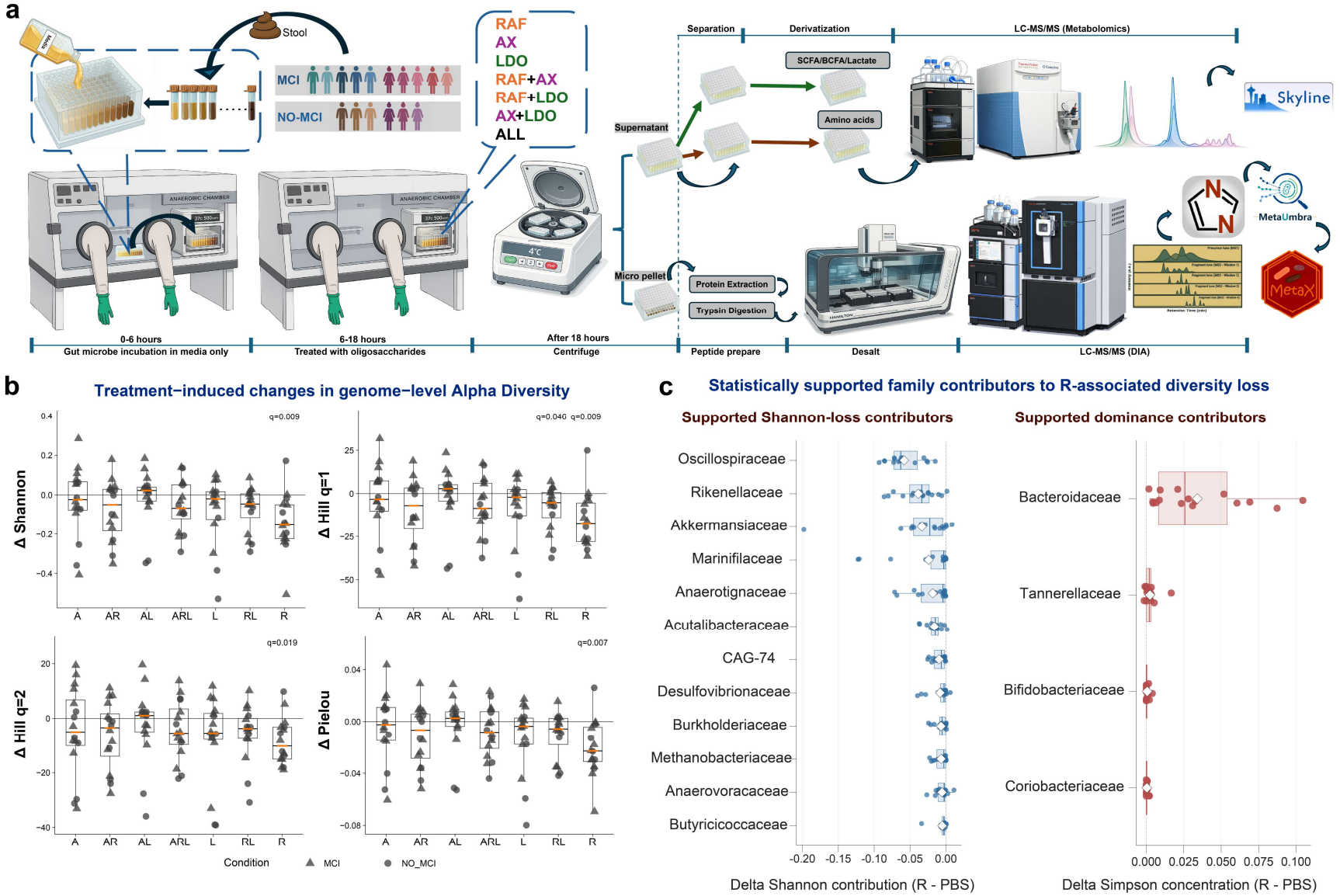
Raffinose reshapes taxonomic diversity. (a) Study workflow. (b) Genome-level alpha-diversity responses across treatments relative to donor-matched PBS controls. Boxplots show the median and interquartile range, and individual points represent donors, with shapes indicating MCI/non-MCI group. BH-adjusted q values are shown for significant treatment responses within each diversity metric. (c) Family-level contributors to the raffinose (R)-associated changes in Shannon diversity and Simpson concentration. Points represent donor-level paired differences, boxplots show the median and interquartile range, and diamonds indicate means. Negative Shannon-component values indicate reduced contributions to diversity, whereas positive Simpson-concentration values indicate increased contributions to dominance. Only statistically supported families are shown. Labels indicate directional donor agreement and BH-adjusted q values.

Alpha diversity was evaluated as donor-matched changes relative to the corresponding PBS control. Most treatments produced limited or variable changes, whereas raffinose (R) showed the strongest and most consistent reduction in genome-level diversity and evenness across multiple metrics (Fig. 1b). A similar pattern was observed at family resolution, where R reduced diversity and evenness while increasing dominance, indicating that community abundance became more concentrated among fewer families (Supplementary Fig. 1b).

Decomposition of Shannon diversity and Simpson concentration showed that the loss of diversity was distributed across several declining families, whereas the increase in dominance was driven primarily by increasing Bacteroidaceae and other positively responding families (Fig. 1c). The major family-level shifts were generally supported by raw intensity responses, indicating that the observed restructuring was not solely attributable to relative abundance normalization (Supplementary Fig. 1c).

Together, these results identify R as producing a distinct shift toward a more uneven taxonomic structure. This treatment-specific ecological response prompted us to examine how treatment composition organized genome-level responses across the complete prebiotic panel.

### Prebiotic composition organizes genome-level response states and responder repertoires

Across the complete prebiotic panel, donor-centered genome-level responses showed strong treatment-associated organization (Fig. 2a). All pairwise treatment comparisons remained significantly distinguishable after multiple-testing correction (*q < 0*.*001*), with the largest separations occurring among the three individual prebiotics and between L-containing and non-L treatments (Supplementary Fig. 2a). These results show that prebiotic composition strongly organized genome-level response states across donors.

**Figure 2.**
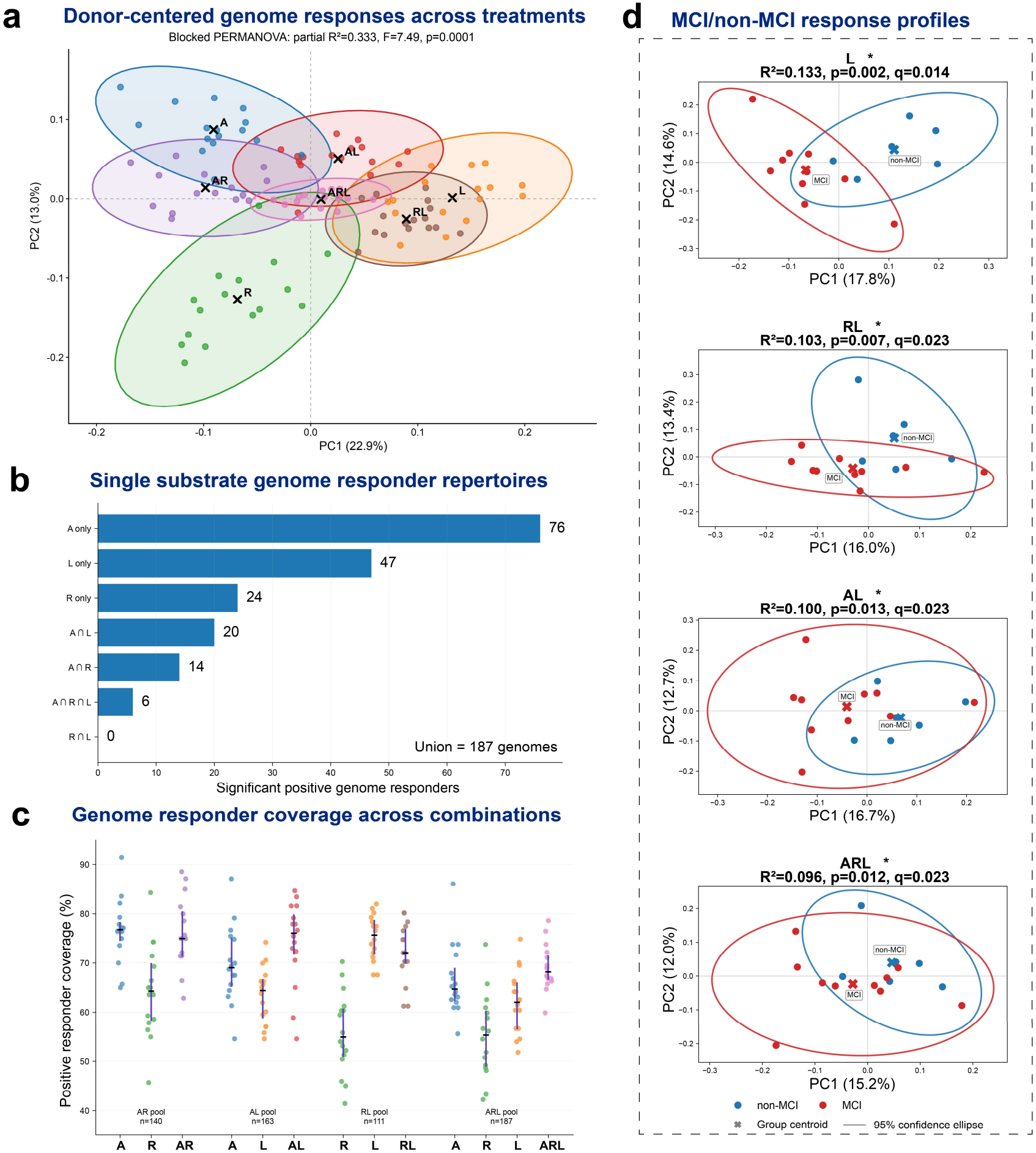
Prebiotic composition shapes genome-level response states. (a) PCA of donor-centered genome-level responses across all treatments. Points represent donor–treatment observations, crosses indicate treatment centroids, and ellipses show 95% confidence regions. The overall treatment effect was assessed by donor-blocked PERMANOVA. (b) Genome responder repertoires of the individual prebiotics A, R and L. Bars show the numbers of genomes unique to or shared among the three prebiotic-specific responder sets. (c) Coverage of individual-prebiotic responder repertoires across prebiotic formulations. Fixed responder pools were defined independently from the corresponding individual-prebiotic responder sets as the union of responders to A and R (AR pool), A and L (AL pool), R and L (RL pool), or A, R and L (ARL pool). Points represent individual donors and horizontal bars indicate median coverage. (d) PCA of genome-level response profiles for L-containing treatments, colored by MCI/non-MCI group. Crosses indicate group centroids, and ellipses show 95% confidence regions. Treatment specific PERMANOVA R^2^, *P* values and BH-adjusted *q* values are shown for each treatment.

We next examined whether the individual prebiotics engaged overlapping or distinct genome responder repertoires. Significant positive responders to A, R and L formed a union of 187 genomes, with substantial prebiotic-specific components (Fig. 2b). Using these independently defined responder sets as fixed reference pools, we quantified the proportion of genomes showing positive responses within each donor under the corresponding individual prebiotics and formulations. The formulations maintained positive responses across substantial fractions of their component associated responder pools (Fig. 2c). Coverage was higher for AR than R, for AL than both A and L, for RL than R, and for ARL than R and L, whereas AR did not differ from A, RL did not differ from L, and ARL did not differ from A after multiple-testing correction. Thus, the individual prebiotics engaged partially distinct responder repertoires, while the formulations showed broad coverage across the repertoires associated with their components.

We then assessed whether genome-level response organization differed between MCI and non-MCI donors. Significant group associated separation was detected under the four L-containing treatments, L, AL, RL and ARL, but not under A, AR or R (Fig. 2d; Supplementary Fig. 2b). Multivariate dispersion did not differ between groups. An exhaustive balanced-group sensitivity analysis, retaining all six non-MCI donors and evaluating all 210 possible six-donor subsets of the MCI group, preserved the stronger effect-size pattern for L-containing treatments (Supplementary Fig. 2c). These findings identify an exploratory, prebiotic-dependent difference in genome-level response organization between the MCI and non-MCI groups.

### Prebiotic treatments organize KO responses and increase microbiome-level functional redundancy

Having established that prebiotic composition organized genome-level response states, we next asked whether these distinct genome-level response states were accompanied by corresponding differences in expressed community function. After filtering for quantitative prevalence, 1,119 KOs were retained for multivariate analysis. PCA of donor-centered KO responses showed clear treatment-associated organization, with significant overall treatment effects (Fig. 3a). All pairwise treatment comparisons also remained significantly distinguishable after multiple-testing correction (Supplementary Fig. 3a). Thus, the seven prebiotic treatments generated distinct global KO response states across donors.

**Figure 3.**
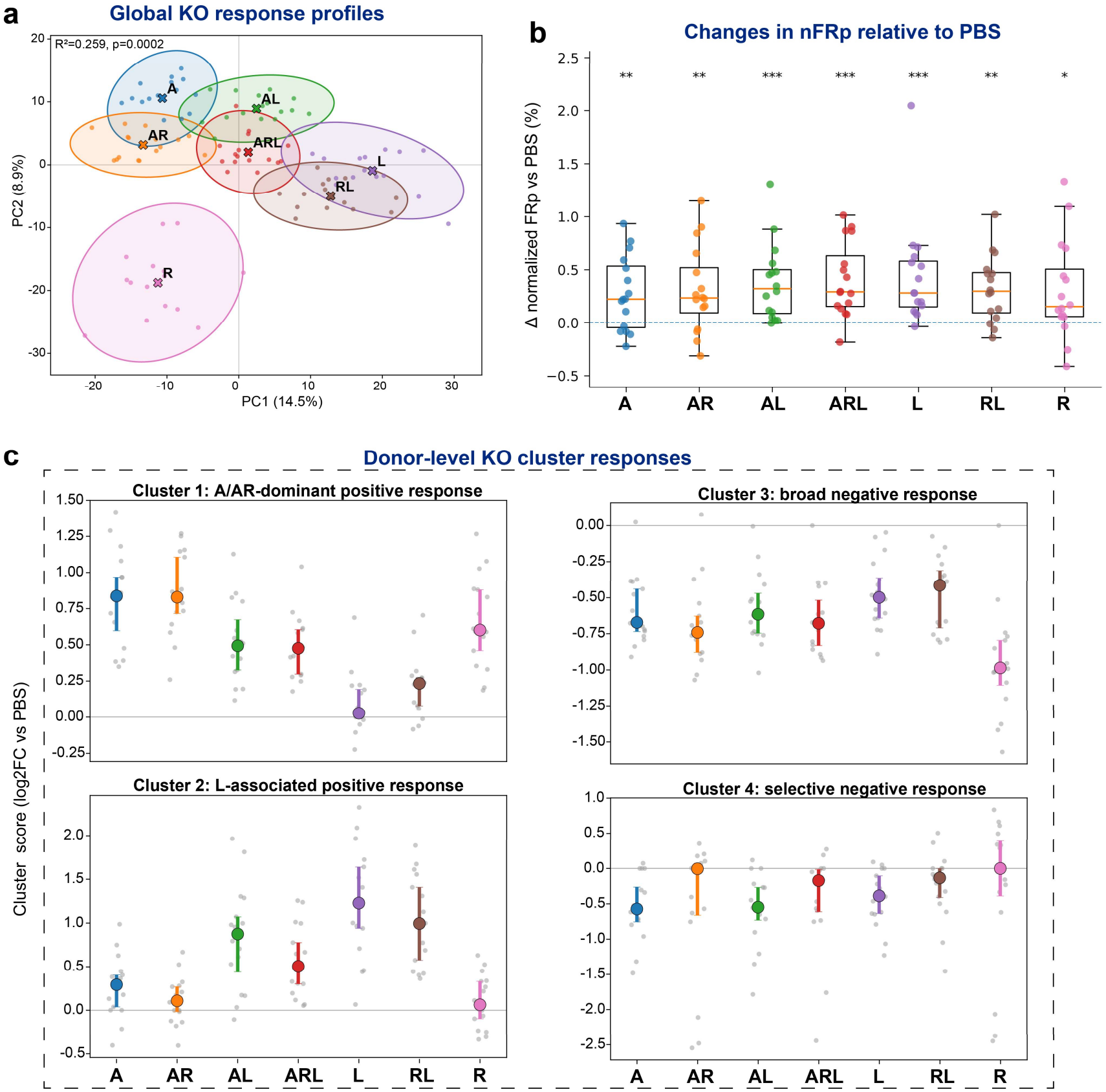
KO response patterns and functional redundancy across prebiotic treatments. (a) PCA of donor-centered global KO response profiles. Points represent donor–treatment observations, colors indicate treatment, and ellipses show 95% confidence regions. The overall treatment effect was assessed by donor-blocked PERMANOVA. (b) Changes in normalized proteome-level functional redundancy (nFRp) relative to donor-matched PBS. Each point represents the within-donor difference between a treatment and its matched PBS control. Boxplots show the median and interquartile range. Asterisks indicate BH-adjusted significance from donor-paired exact sign-flip tests. (c) Donor-level responses of the four KO functional clusters. Grey points represent individual donors, and colored points and error bars indicate treatment-level summaries and 95% confidence intervals.

We next examined whether these distinct global KO response profiles were accompanied by changes in microbiome-level functional redundancy. Following the framework described by Li et al.^14^, all seven treatments showed significantly higher normalized FRp (nFRp) than their donor-matched PBS controls after multiple-testing correction (Fig. 3b). However, nFRp did not differ significantly among the seven treatments (Friedman P = 0.570). Thus, despite clearly distinct global KO response profiles among treatments, prebiotic exposure was consistently associated with an increase in the overall functional overlap among genomes within each microbiome.

Among these KOs, 709 showed treatment-responsive patterns and were grouped into four clusters based on their seven-treatment response profiles (Fig. 3c; Supplementary Fig. 3b, c). Cluster 1 comprised 269 KOs and showed the strongest positive responses under A and AR, with weaker positive responses under several other treatments. Cluster 2 comprised 81 KOs and showed positive responses predominantly under L-containing treatments, particularly L, RL and AL. Cluster 3 comprised 216 KOs and showed broad negative responses across treatments, with the strongest decrease under R. Cluster 4 comprised 143 KOs and showed more selective negative responses, particularly under A and AL, with little coordinated response under AR or R.

Functional enrichment was limited to selected clusters (Supplementary Fig. 3c). Cluster 2 was enriched for signaling- and motility-related pathways and included carbohydrate-processing functions, whereas Cluster 3 was enriched for pathways associated with amino-acid and alternative carbohydrate utilization, including other glycan degradation. This enrichment prompted a focused examination of glycan-degradation functions that can contribute to the processing of host-derived glycans (Supplementary Fig. 3d). Together, these results show that prebiotic composition shaped distinct expressed functional responses, whereas increased microbiome-level functional redundancy was broadly shared across treatments.

### Prebiotic treatments reorganize the taxonomic contributors to expressed functions

Functional redundancy summarized the functional similarity among genomes within each microbiome, but does not indicate whether the same genomes support individual functions across treatments. We therefore examined treatment-associated turnover in genome-level functional contributors. Turnover differed strongly among treatments, with R showing the highest and L the lowest median turnover (Fig. 4a). Addition of low-dose R significantly increased genome-level turnover in the L background, whereas no corresponding increase was detected between A and AR or between AL and ARL (Supplementary Table 2).

**Figure 4.**
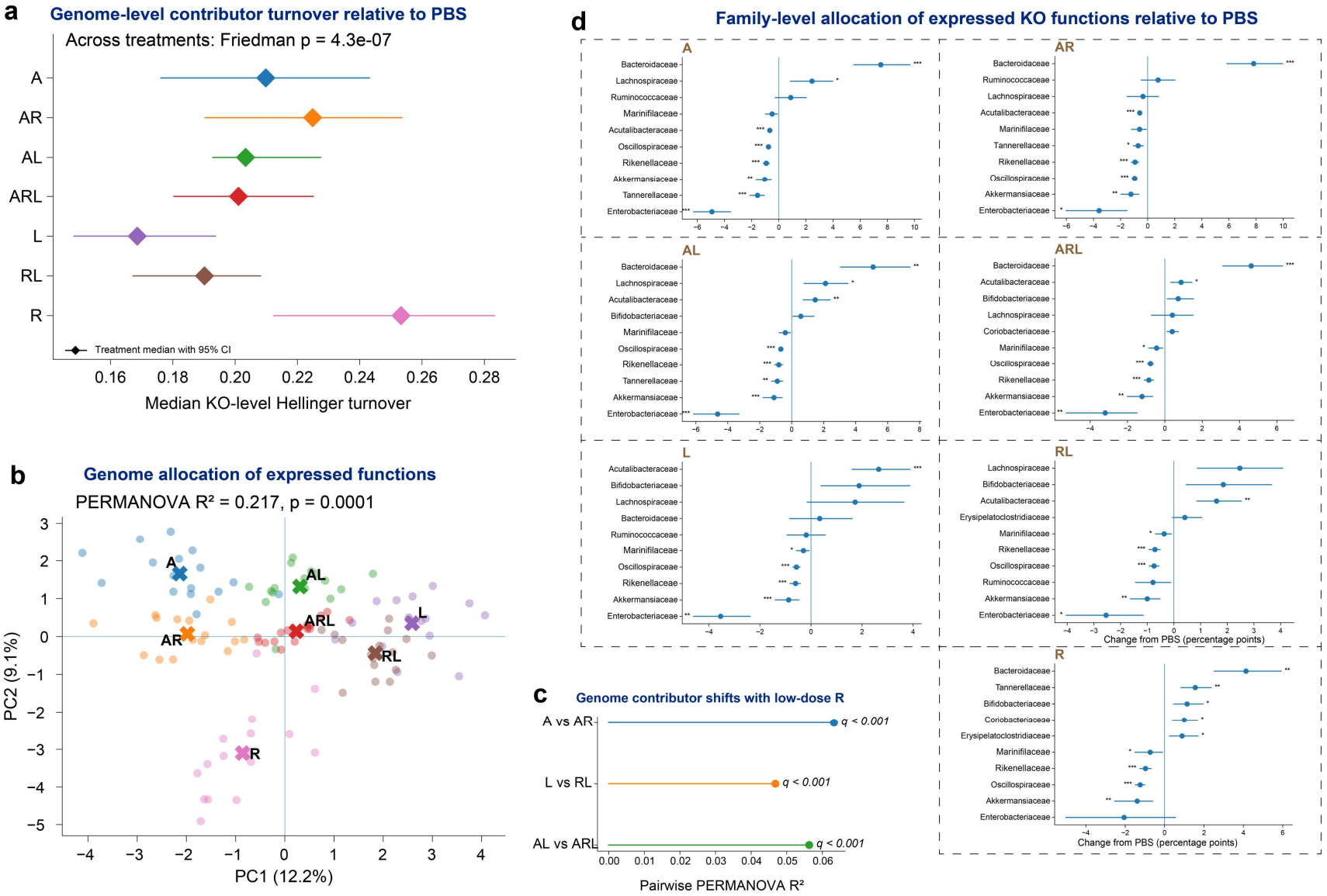
Functional contributor turnover and taxonomic reorganization across prebiotic treatments. (a) Genome-level functional contributor turnover relative to PBS across treatments. Diamonds indicate treatment medians and horizontal lines show 95% confidence intervals. The overall treatment effect is shown. (b) PCA of genome–KO contributor-response profiles across prebiotic treatments. Points represent donor–treatment observations and crosses indicate treatment centroids. (c) Pairwise differences in genome–KO contributor profiles for A versus AR, L versus RL, and AL versus ARL. Points show pairwise PERMANOVA R^2^ values; BH-adjusted q values are indicated. (d) Family-level allocation of expressed KO functions relative to PBS. Points show mean changes in family contribution share in percentage points, and horizontal lines indicate 95% confidence intervals. Asterisks indicate BH-adjusted significance.

Beyond turnover magnitude, genome/family–KO contributor profiles showed strong treatment-associated organization (Fig. 4b, Supplementary Fig. 4a). All treatments showed significant displacement from PBS at both genome and family resolution (Supplementary Fig. 4b), and genome-level contributor profiles differed between each matched formulation with and without low-dose R (A versus AR, L versus RL, and AL versus ARL; Fig. 4c).

Family-level allocation further showed that these changes were taxonomically structured (Fig. 4d). Bacteroidaceae allocation increased across A-containing treatments, whereas L-containing treatments involved broader shifts among Acutalibacteraceae, Lachnospiraceae, Bifidobacteriaceae and other families. R produced a distinct redistribution across several families. Matched comparisons with and without low-dose R further showed background-dependent family-level reallocations (Supplementary Fig. 4c).

Genome-level contributor configurations also showed exploratory MCI/non-MCI differences under L and AL, with weaker non-significant associations under RL and ARL and no detectable differences under A, AR or R (Supplementary Fig. 4d). Multivariate dispersion did not differ between groups. Together, these results show that prebiotic treatments differed not only in aggregate functional responses, but also in the identities and relative contributions of taxa supporting those functions, despite the broadly increased proteome-level functional redundancy across treatments.

### Arabinoxylan-associated CAZyme responses reveal Bacteroides-centered functional specialization

Given the central role of carbohydrate-active enzymes in the degradation of complex dietary carbohydrates, we next focused on CAZyme responses across the prebiotic treatments. Across 258 CAZyme features, detection profiles showed clear treatment-associated organization, with A-containing treatments forming a distinct group (Fig. 5a). Significant detection gains were observed exclusively under A-containing treatments, with 30, 22, 27 and 21 features gained under A, AR, AL and ARL, respectively (Fig. 5b). Nineteen of these features were shared across all four A-containing treatments, defining an A-core enriched in functions associated with xylan and arabinoxylan processing (Fig. 5c). Quantitative CAZyme responses showed a similar overall treatment structure (Supplementary Fig. 5a, b).

**Figure 5.**
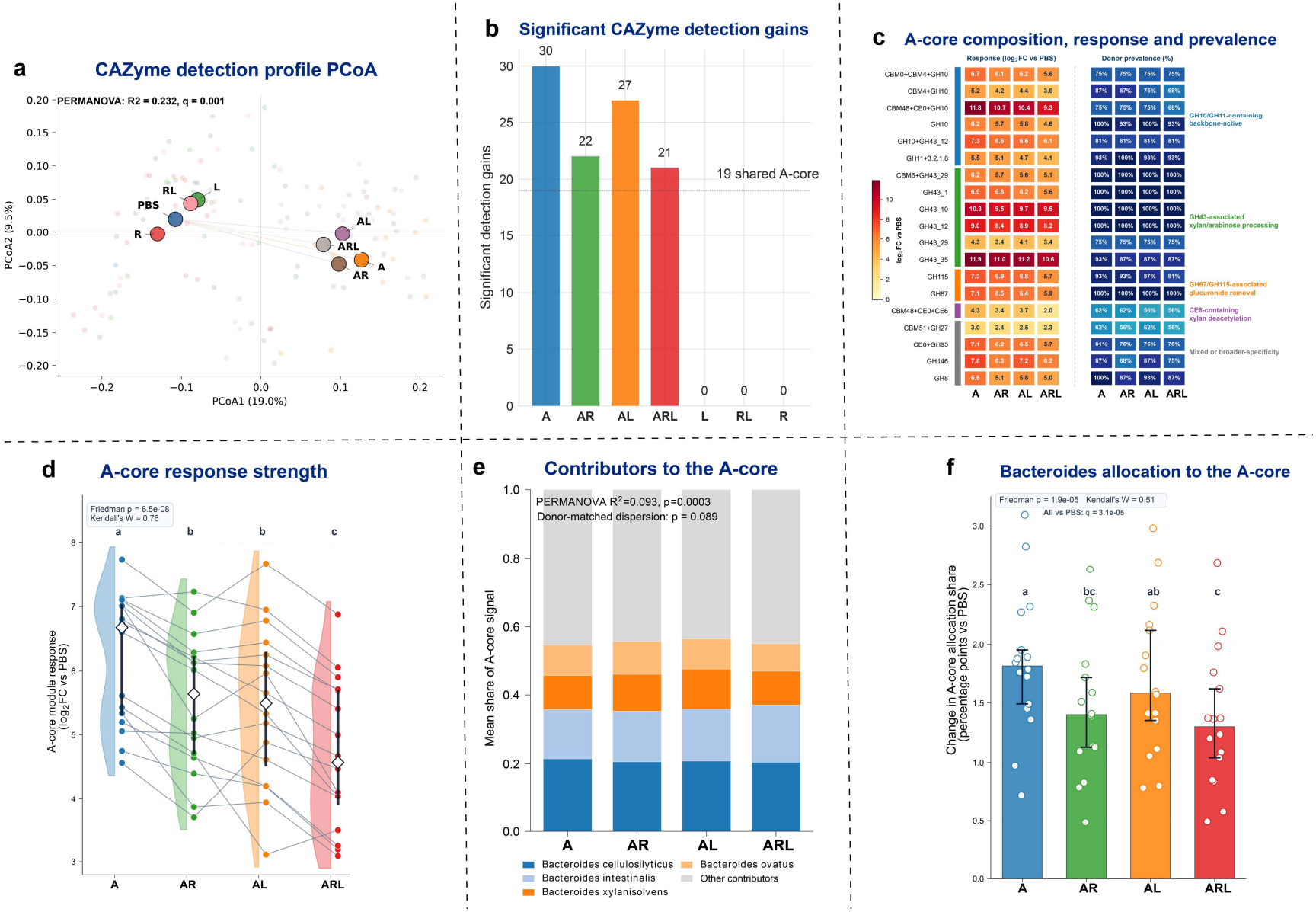
Arabinoxylan-associated CAZyme responses and Bacteroides functional allocation. (a) PCoA of CAZyme detection profiles across PBS and the seven prebiotic treatments. Points represent donor-level profiles and larger symbols indicate treatment centroids. (b) Numbers of CAZyme features showing significant detection gains under each treatment. Nineteen features shared across all four A-containing treatments define the A-core. (c) Composition, response magnitude and donor prevalence of the 19 A-core CAZyme features across A, AR, AL and ARL. (d) Donor-level A-core response strength across the four A-containing treatments. Points represent individual donors and lines connect matched donor responses. Letters indicate significant pairwise differences after multiple-testing correction. (e) Taxonomic contributors to the A-core across A-containing treatments. Stacked bars show the mean share of A-core signal contributed by major Bacteroides genomes and other contributors. (f) Change in the proportion of aggregate Bacteroides protein signal allocated to A-core CAZymes relative to PBS. Points represent individual donors and bars summarize treatment-level responses. Letters indicate significant pairwise differences.

The A-core response was consistently positive across A-containing treatments but differed in magnitude, with the strongest response under A and the weakest under ARL (Fig. 5d). Contributions to the A-core were concentrated among several *Bacteroides* genomes, although contributor profiles differed among A-containing treatments (Fig. 5e; Supplementary Fig. 5c). Consistent with this taxonomic contribution, the proportion of aggregate *Bacteroides* protein signal allocated to A-core CAZymes increased by 1.30–1.82 percentage points relative to PBS across all four A-containing formulations (Fig. 5f). Together, these results indicate a shared arabinoxylan-associated functional response accompanied by increased relative *Bacteroides* investment in the corresponding CAZyme repertoire.

Broader CAZyme taxon–function responses were also treatment specific, with A-containing, L-containing and R treatments showing distinct contributor patterns (Supplementary Fig. 5d, e). Exploratory MCI/non-MCI differences in CAZyme contributor profiles were additionally observed under L-containing treatments (Supplementary Fig. 5f), extending the treatment-dependent group differences observed at broader community-response levels.

### Prebiotic treatments are associated with distinct endpoint metabolite profiles

We next examined whether the distinct ecological and functional responses to the prebiotic treatments were reflected in net endpoint metabolite profiles (Supplementary Table 3 and 4). All seven treatments showed positive endpoint responses for acetate, propionate and butyrate relative to donor-matched PBS controls, but their treatment patterns differed among the three major SCFAs (Fig. 6a–c). Acetate and propionate responses were highest under A- and AR-containing conditions and lowest under L and RL, whereas butyrate showed a different pattern, with higher responses under AL and L and the lowest median response under AR. Treatment differences were more pronounced for acetate and propionate than for butyrate (Supplementary Fig. 6a).

**Figure 6.**
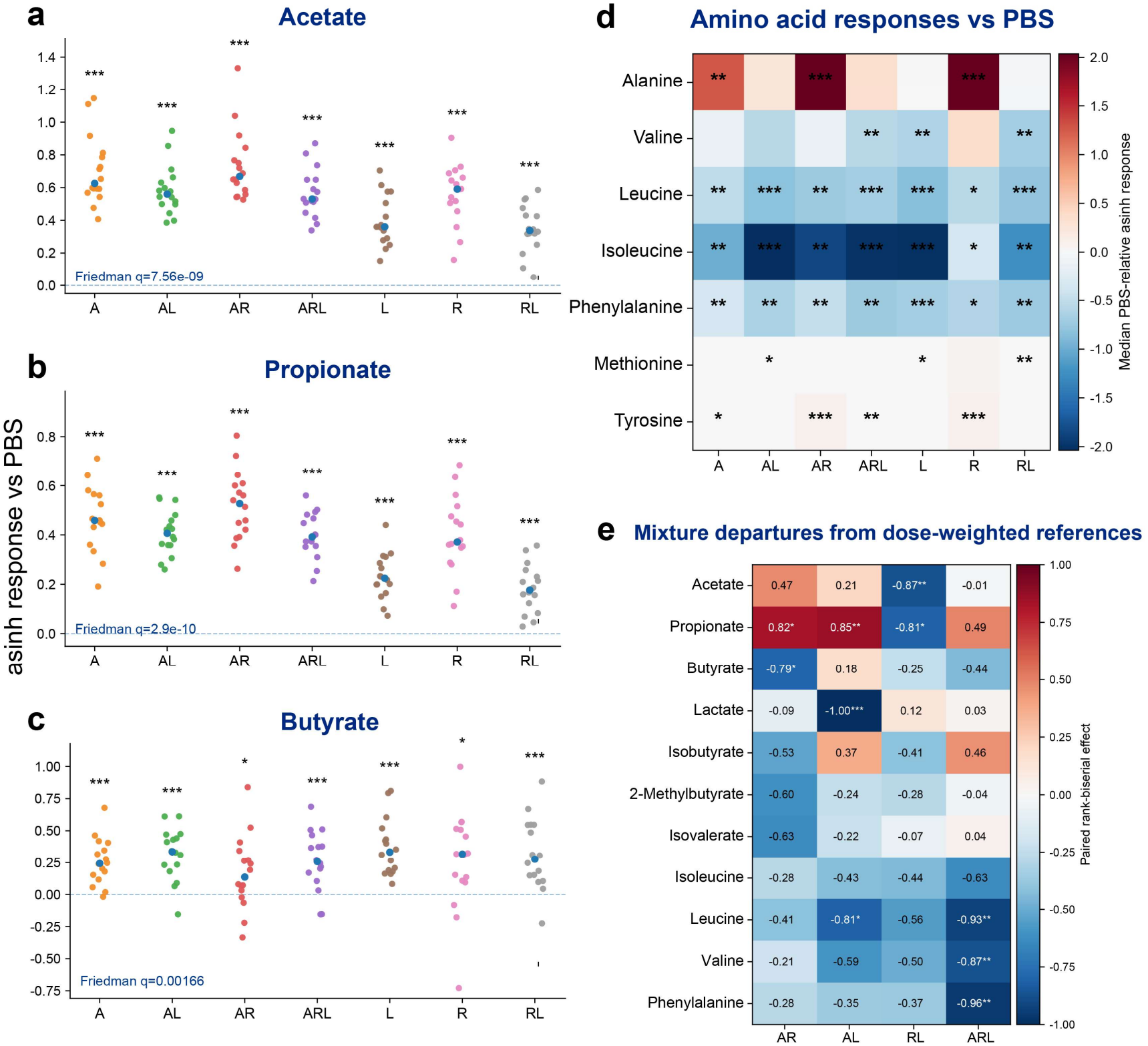
Endpoint metabolite responses across prebiotic treatments. (a-c) PBS-relative responses of acetate (a), propionate (b) and butyrate (c) across treatments. Points represent individual donors and diamonds indicate treatment medians. Asterisks indicate significant responses relative to PBS. Overall Friedman *q* values are shown. (d) PBS-relative amino-acid responses across treatments. Cell colors indicate median responses and asterisks indicate significant changes relative to PBS. (e) Mixture departures from dose-weighted references across metabolite endpoints. Cell values and colors show paired rank-biserial effect sizes; asterisks indicate significant departures after multiple-testing correction.

The broader metabolite panel revealed additional treatment-dependent responses (Supplementary Fig. 6b). 2-Methylbutyrate and isovalerate were lower relative to PBS across treatments, with the strongest decreases under R, whereas lactate and isobutyrate showed more formulation-dependent patterns. Amino-acid responses were similarly heterogeneous (Fig. 6d). Isoleucine, leucine and phenylalanine were consistently lower across treatments, while alanine and tyrosine showed treatment-specific increases; valine and methionine showed decreases under selected formulations.

Mixture responses also showed endpoint-specific departures from dose weighted references (Fig. 6e). AR and AL showed greater propionate responses than their corresponding references, whereas AR showed a lower butyrate response and AL a lower lactate response. RL showed lower acetate and propionate responses, while ARL showed negative departures for several amino acids. Thus, departures from dose weighted references varied across both prebiotic formulations and metabolic endpoints.

Across treatments, pathway-level protein responses did not consistently parallel the corresponding endpoint metabolite responses. Propionate-related KOs showed branch-specific responses, with several 1,2-propanediol- and acrylate-associated functions decreasing despite positive endpoint propionate responses, while butyrate-related KOs showed similarly heterogeneous responses across pathway steps (Supplementary Fig. 6c, d). Family-resolved Cluster 3 responses were also associated with decreases in 2-methylbutyrate and isovalerate for selected families (Supplementary Fig. 6e). Together, these results show that net endpoint metabolite responses were treatment dependent but did not directly mirror functional responses.

## Discussion

This study supports a resource-allocation framework for microbiome responses to fermentable prebiotic ingredients. Treatment composition strongly organized within-donor responses, whereas donor specific community context influenced how those responses were implemented across microbial contributors and reflected in endpoint metabolites. Metaproteome-inferred taxonomic responses, aggregate functional abundance, functional redundancy, contributor organization and metabolite responses were related but not interchangeable readouts. All prebiotic treatments increased nFRp relative to PBS, whereas global KO responses and contributor organization remained strongly treatment dependent. Thus, greater overall functional overlap among genomes did not imply identical functional response states or stable taxonomic contributors. These observations suggest that nutritional perturbations do not simply stimulate or suppress particular microorganisms, but redistribute microbial functional investment within an existing community. The resulting ecological, functional and metabolic responses are therefore coupled but not necessarily proportional.

The distinct responses to arabinoxylan, raffinose and green banana flour illustrate different modes of this reorganization. The strong treatment associated organization is consistent with human and ex vivo studies showing that discrete fiber structures generate distinct microbial and SCFA responses and that dietary carbohydrates can induce donor specific responses not evident from taxonomy alone^8,11^. Arabinoxylan provided the clearest example of ingredient matched functional specialization. Its shared CAZyme response is consistent with the polysaccharide-utilization systems used by human colonic Bacteroidetes to bind, debranch and depolymerize complex arabinoxylans^15^. Our findings further showed increased allocation of aggregate *Bacteroides* protein signal toward the shared arabinoxylan associated CAZyme repertoire, indicating a shift in relative functional investment rather than simply greater representation of the contributing organisms. Raffinose produced a different response, characterized by reduced diversity and evenness together with the greatest functional contributor turnover, indicating substantial reorganization of both community structure and the taxa supporting expressed functions. Green banana flour-containing treatments showed a distinct functional response pattern and the strongest exploratory MCI/non-MCI differences. Because green banana flour is a resistant-starch-rich whole-food ingredient, components of the food matrix in addition to resistant starch may have contributed to these responses.

Several formulations retained positive responses across substantial fractions of the responder pools defined from their individual component prebiotics. Systematically designed fiber mixtures have similarly been reported to broaden taxonomic support and alpha diversity relative to some individual components^16^. However, responder breadth and microbiome-level functional redundancy capture different properties of community organization. Functional redundancy has been proposed as a measure of functional overlap among taxa beyond taxonomic diversity alone^14^. In our study, nFRp increased under all treatments relative to PBS but did not differ significantly among the seven treatments, despite strongly treatment specific KO response states. Contributor turnover and contributor configurations were also strongly treatment dependent, indicating that greater overall functional overlap could coexist with substantial reorganization of the taxa supporting individual functions.

The coordinated negative responses in functional cluster 3 provide a complementary view of functional reorganization. This cluster included functions associated with amino acid and alternative carbohydrate utilization, including glycan degradation, indicating that exposure to fermentable ingredients was accompanied by reduced representation of several functions involved in amino-acid and alternative carbohydrate utilization. Fiber deprivation can increase microbial use of host glycans^17^, whereas recent metaproteomic evidence indicates that dietary fibers and mucin glycans may also be utilized in parallel^18^. The negative responses observed here therefore indicate reduced representation of selected glycan degradation functions rather than loss of glycan utilization itself. Together with the arabinoxylan-matched specialization described above, these responses are consistent with a broader reprioritization of functional investment according to the available nutrient environment.

Importantly, pathway-level protein and endpoint metabolite responses showed different patterns across treatments. Propionate and butyrate concentrations were accompanied by heterogeneous responses across associated pathway proteins, and lower endpoint amino acid responses were not uniformly accompanied by corresponding changes in BCFAs. Protein abundance indicates the relative representation of metabolic machinery, but does not directly measure pathway flux. Endpoint metabolite concentrations additionally reflect the balance of change during incubation. The formulation comparisons further illustrated this distinction. Mixture responses showed endpoint specific departures from dose-weighted component references, but these departures were not consistently aligned across SCFAs or amino acids. Because these references assume proportional scaling of the individual-component responses, they are descriptive and cannot distinguish formulation-dependent effects from nonlinear dose-response behavior. Collectively, these observations show why function abundance, functional contributor organization and endpoint metabolite accumulation should not be treated as equivalent measures of microbial metabolic activity.

Previous cross-sectional studies have reported baseline taxonomic differences between cognitive-status groups^3^. In our smaller cohort, we did not observe statistically significant MCI/non-MCI separation in the PBS-cultured community profiles, although statistical power to detect modest group differences was limited. Instead, group-associated differences emerged under L-containing treatments, and were observed across genome-level and taxon-resolved functional response configurations. These findings do not indicate a generalized difference in microbiome responsiveness associated with MCI, but suggest that donor associated differences may become more apparent under particular prebiotic perturbations. Baseline microbial features have previously been shown to help predict responses to resistant-starch supplementation^19^, but baseline profiles alone do not directly reveal which organisms support expressed functions after exposure. Standardized ex vivo challenges may therefore complement baseline profiling by revealing response phenotypes that are not evident under control conditions. Given the small and unbalanced cohort, however, these MCI/non-MCI findings remain exploratory and hypothesis-generating and require validation in larger, balanced populations.

Several limitations define the scope of these findings. The ex vivo batch system lacks host absorption, epithelial and immune interactions, spatial organization, transit and continuous nutrient delivery, and stool derived communities primarily represent distal luminal microbiota. A single endpoint after 12 h of ingredient exposure cannot distinguish early functional induction from later ecological succession. Endpoint metabolite measurements represent net concentrations and do not provide direct metabolic flux measurements, and the targeted metabolite panel does not capture all possible fermentation products. Only one total treatment dose and one ratio for each formulation were tested, and the dose-weighted references cannot distinguish formulation effects from nonlinear dose responses. The cohort was small and unbalanced between MCI and non-MCI donors, and other donor characteristics, including habitual diet and metabolic health, may contribute to the observed associations.

Taken together, this study shows that responses to the tested dietary ingredients and their formulations cannot be fully characterized by changes in taxa, functions or metabolites alone. Taxon-resolved metaproteomics distinguished changes in functional abundance from community-level redundancy and from changes in the organisms supporting those functions. Microbiome-level functional redundancy increased across all prebiotic treatments, while contributor turnover remained strongly treatment dependent, showing that greater overall functional overlap can coexist with substantial reorganization of taxonomic contributors. The exploratory MCI/non-MCI differences were also treatment dependent, emerging primarily under selected L-containing conditions rather than in PBS-cultured communities. Together, these findings support the use of taxon-resolved functional analysis to characterize how microbial communities implement responses to prebiotic perturbations and provide a basis for future studies using larger balanced cohorts, multiple doses and time points, and *in vivo* validation.

## Methods

### Study participants and ex vivo fermentation

Fecal samples were obtained from six older adults without mild cognitive impairment and ten older adults diagnosed with mild cognitive impairment, aged 71–84 years (Supplementary Table 1). None of the donors had received antibiotics or experienced gastrointestinal illness within one month prior to sample collection. Sample collection was approved by the University of Ottawa Office of Research Ethics and Integrity under protocols H-09-23-4985 and H-09-22-8466 and by the Bruyère Research Ethics Board (M16-19-039). All participants provided informed consent.

Fecal microbiomes were cultured using a modified RapidAIM ex vivo fermentation workflow^11,13,20,21^. The ingredient panel comprised arabinoxylan (A; wheat-derived), raffinose (R), green banana flour (L, used without prior removal of digestible starch), and four formulations containing the same total added mass of 10 mg/mL: AR (8:2), AL (5:5), RL (2:8) and ARL (4:2:4). PBS served as the vehicle control. Each donor–treatment combination was prepared in technical triplicate.

Microbiome preparations were pre-incubated anaerobically for 6 h, followed by ingredient addition and a further 12 h incubation. After 18 h, microbial pellets and culture supernatants were collected for metaproteomic and targeted metabolomic analyses, respectively^13,20^.

### Metaproteomic and metabolomic profiling

Microbial proteins were extracted and digested using a modified SPEED^22^ workflow and analyzed by data-independent acquisition LC–MS/MS on an Orbitrap Astral platform. Raw files were searched jointly using DIA-NN^23^ v2.3.0 with InfinDIA against the MGnify Unified Human Gastrointestinal Protein reference database^24^ v2.0.2. Precursor and protein-group outputs were controlled at 5% false discovery rate. Statistically supported genomes were identified using MetaUmbra^25^ v1.4, and taxonomic, functional and operational taxon–function annotations were generated using MetaX^10^.

SCFAs, branched-chain fatty acids (BCFAs) and lactate were quantified by 3-NPH derivatization-based^26^ UPLC–MS/MS. Amino acids were quantified using AQC derivatization^27^ and LC–MS/MS. Metabolite peak integration and quantification were performed in Skyline^28^ v23.

### Data analysis

#### Data processing and statistical analysis

All analyses were performed at the donor–treatment level after technical replicates were summarized by the median. Treatment responses were calculated relative to the donor-matched PBS control. Taxonomic profiles were analyzed after Hellinger transformation, metaproteomic responses were represented as donor-matched log_2_ fold changes, and metabolite concentrations were corrected using the corresponding treatment-only controls before donor-matched responses relative to PBS were calculated. Statistical tests preserved the repeated-measures donor structure. Overall treatment effects were evaluated using Friedman tests for univariate responses and donor-blocked PERMANOVA for multivariate profiles. Donor-matched contrasts were tested using paired Wilcoxon signed-rank tests or exact sign-flip tests. MCI/non-MCI group differences were evaluated separately within treatments or across the treatment-response configuration, with PERMDISP used to assess multivariate dispersion. P values were adjusted using the Benjamini–Hochberg procedure within prespecified analysis families. An adjusted q value below 0.05 was considered statistically significant. Detailed response definitions, feature filters, permutation schemes and sensitivity analyses are provided in the Supplementary Methods.

### Taxonomic and functional response analyses

Genome-level responses were characterized using alpha-diversity metrics and PBS-centered multivariate community profiles. Family-level decomposition was used to identify taxa contributing to treatment-associated changes in diversity and dominance. Global protein-level functional responses were analysed using KEGG Orthology abundances. Prevalent KOs were retained for multivariate analysis, and treatment-responsive KOs were grouped into coordinated response clusters according to their seven-treatment response profiles. Functional enrichment was evaluated using KEGG pathway and functional-category annotations. For each donor–treatment sample, microbiome-level functional redundancy was quantified using normalized FRp (nFRp) following Li et al.^14^, with genomes used as the taxonomic units. Pairwise functional similarity among genome-level expressed KO profiles was calculated using weighted Jaccard similarity and weighted by genome-level proteomic abundance. Taxon-resolved KO signals were separately used to evaluate contributor turnover and family-level functional allocation. Multivariate contributor-response analyses were restricted to a common set of KOs detected across all donor–treatment units.

### CAZyme and metabolite analyses

CAZyme responses were analyzed using both detection and quantitative abundance profiles. Feature-level gains and losses were evaluated relative to donor-matched PBS, and the A-core module was defined as the CAZyme features showing significant gains under all four A-containing treatments. Taxon-resolved CAZyme analyses were used to identify the genomes contributing these functions and to quantify the proportion of genome associated protein signal allocated to the A-core module. SCFAs, BCFAs, lactate and amino acid responses were compared across treatments and related to targeted KO responses from selected fermentation pathways. Mixture responses were also compared with dose-weighted component-based references. These references were used descriptively and were not interpreted as formal tests of additivity or synergy. Family-resolved functional-cluster responses were associated with metabolite responses after adjustment for donor and treatment effects, with significance evaluated by whole-donor permutation testing.

Detailed information is provided in the Supplementary Methods.

## Data availability

The mass spectrometry proteomics data generated in this study have been deposited in the ProteomeXchange Consortium via the PRIDE^29^ partner repository under accession number PXD081001. The raw metabolomics data have been deposited in the MetaboLights^30^ repository under accession number MTBLS16454.

## Acknowledgements

This study was supported by the NSERC-CREATE Technologies for Microbiome Science and Engineering (TECHNOMISE) program (grant CREATE-497995-2017 awarded to D.F.). A.Z. was supported by a scholarship from the China Scholarship Council (CSC) and received financial support from Quadram Institute Bioscience for a research visit related to this study. The authors gratefully acknowledge all study participants and thank Victoria Cotnam and Sarah Yasmin for their assistance in coordinating study visits. ChatGPT and Gemini were used to improve the English language presentation of this manuscript and assist in generating the instrument illustration in the workflow figure.

## Author contributions

A.Z. designed and performed most experiments, processed and analyzed the data, prepared the figures, and wrote the original draft. Q.W. processed the data and contributed to data analysis, figure visualization, and sample preparation. H.Q. performed the amino acid and SCFA assay procedures. J.M. designed and supervised the study, contributed to conceptualization and methodology, collected part of the samples, and reviewed and revised the manuscript. Z.N. was responsible for mass spectrometry operation. N.M. coordinated participant recruitment and collection of a subset of the samples used in this study. A.F. oversaw these recruitment and sample collection activities and provided guidance. D.F. designed and supervised the project, contributed to conceptual development and methodology, secured funding, and reviewed and revised the manuscript.

